# Microbial catabolism of a toxic tomato metabolite determines a beneficial interaction in the rhizosphere

**DOI:** 10.64898/2026.12.16.774091

**Authors:** Kyoko Takamatsu, Koharu Nagai, Tomoaki Sato, Haruki Yamamoto, Masaru Nakayasu, Shinichi Yamazaki, Yuichi Aoki, Atsushi J. Nagano, Kazufumi Yazaki, Akifumi Sugiyama

**Author notes:** These authors contributed equally and their names can be prioritized in the CV. Kyoko Takamatsu, Department of Life Sciences, Graduate School of Arts and Sciences, The University of Tokyo, Tokyo, 153-8902, Japan.

## Abstract

- Plant roots release specialized metabolites that shape rhizosphere microbial communities. While root-associated bacteria enriched by these metabolites possess gene clusters for the catabolism of plant specialized metabolites, the significance of this metabolic capacity in rhizospheric interactions has remained unclear.
- Here, we investigated how the metabolic capacity of root-associated commensal bacteria influences their enrichment, persistence, and interactions with host plants. Using tomato (*Solanum lycopersicum*), a steroidal glycoalkaloid α-tomatine, and a root-associated *Sphingobium* sp. as a model system, we generated a gene-disruption mutant of α-tomatine catabolism in *Sphingobium* sp. RC1, isolated from tomato roots. We compared RC1 wild-type and mutant strains to assess colonization and effects on host plant growth.
- *Sphingobium* sp. RC1 promoted root growth and induced host genes associated with cell wall and α-tomatine biosynthesis. Gene disruption hindered bacterial tolerance to and utilization of α-tomatine, reduced competitive fitness in a pseudo-rhizosphere system, and failed to show significant root growth promotion, suggesting that association with the root facilitated by α-tomatine catabolism is a prerequisite for growth-promoting effects.
- These results demonstrate that the catabolism of plant specialized metabolites represents a key ecological trait that enables root colonization and the functional impact of commensal bacteria in the rhizosphere.

## Introduction

Modern agriculture faces the challenge of increasing crop yields to meet the demands of growing populations while reducing the use of synthetic fertilizers and pesticides. Increasing attention has been directed toward plant-associated microbiota, which comprise diverse microorganisms, including bacteria, fungi, and oomycetes, that interact with host plants. These microbial communities can influence plant performance through multiple mechanisms, such as nutrient acquisition, suppression of pathogens, and modulation of host immune responses (Copeland et al., 2025). The assembly of root-associated microbiota is the result of complex interactions among various factors, including the host plant, environment, and soil microbial communities. Interactions between plants and rhizosphere microorganisms encompass a spectrum ranging from mutualistic to pathogenic, with a large proportion of associations generally classified as commensal, in which microorganisms colonize plant tissues without causing negative effects (Fitzpatrick et al., 2020). Although commensal bacteria do not necessarily provide direct benefits to the host, accumulating evidence suggests that some commensals can influence plant performance depending on the environmental context and community composition (Luo et al., 2025). For example, certain commensal *Pseudomonas* strains have been reported to enhance resistance of *Arabidopsis thaliana* against pathogens under conditions in which effective root colonization is established before pathogen challenge (N. R. Wang et al., 2022). These observations highlight the beneficial potential of commensal bacteria in the microbiota and underscore the need to understand the molecular and ecological mechanisms underlying commensal plant–microbe interactions in the rhizosphere.

Root exudates, a diverse mixture of metabolites released from plant roots, play a central role in influencing these dynamics (Nakayasu, et al., 2023; B. K. Singh et al., 2025). Notably, plant specialized metabolites (PSMs) have been shown to affect the composition of root and rhizosphere microbiomes by selectively enriching or depleting specific microbial taxa in the soil (Hong et al., 2022; G. Singh et al., 2023; Sugiyama, 2023; X. Wang et al., 2024). Recent research has demonstrated that root-associated bacteria enriched with PSMs frequently exhibit catabolic capabilities towards these compounds. For instance, *Arthrobacter* spp., enriched in the rhizosphere of tobacco (*Nicotiana tabacum*), possess genes that enable the catabolism of nicotine, a toxic alkaloid found in tobacco roots (Shimasaki et al., 2021). Similarly, maize (*Zea mays*) roots enrich bacteria tolerant to root-secreted benzoxazinoids, and gene clusters responsible for benzoxazinoid catabolism have been identified in *Microbacterium* and *Sphingobium* (Thoenen et al., 2024, 2025). In soybean (*Glycine max*), isoflavones selectively enrich the members of the family Comamonadaceae, within which an isoflavone catabolism gene cluster has been identified in the several strains isolated from soybean roots (Aoki et al., 2024). While these studies suggest a link between PSM secretion and the enrichment of specific bacterial taxa, how their metabolic capacities contribute to adaptation within the host environment and influence host plant functions remains largely unexplored.

Tomato (*Solanum lycopersicum*) is one of the most economically and nutritionally important vegetable crops. Harnessing the potential of plant-associated microbiota to reduce excessive reliance on chemical fertilizers is increasingly recognized as a crucial strategy for sustainable production (Flores et al., 2024). We previously identified that α-tomatine, a toxic steroidal glycoalkaloid that contributes to plant defense against pathogens and herbivores (You & van Kan, 2021), is secreted from tomato roots into the rhizosphere. Its tetrasaccharide moiety confers amphipathic properties, enabling α-tomatine to interact with membrane sterols and disrupt cell membranes. In contrast, tomatidine, the aglycone of α-tomatine, lacks this sugar moiety and exhibits markedly reduced membrane-disrupting activity (You & van Kan, 2021). In the tomato, α-tomatine secretion reaches approximately 50 nmol g^−1^ root fresh weight day^−1^ at an early growth stage, while rhizosphere soils of field-grown plants contain about 0.30-0.95 µmol g^−1^ soil (Nakayasu et al., 2021). Tomatidine is detected in root exudates and rhizosphere soils, although at considerably lower levels than α-tomatine (Nakayasu et al., 2021). α-Tomatine influences root-associated microbiota by facilitating the enrichment of *Sphingobium* spp. (Nakayasu et al., 2021). Subsequently, we isolated an α-tomatine-degrading strain, *Sphingobium* sp. RC1 (JCM36668) from tomato roots. The complete genome sequence of RC1 is available in DDBJ under accession numbers AP027306–AP027309. Through genome and transcriptome analyses, coupled with in vitro enzymatic characterization, we revealed that *Sphingobium* sp. RC1 possesses glycoside hydrolase genes encoding enzymes capable of sequentially removing sugar moieties from α-tomatine, ultimately yielding tomatidine (Nakayasu et al., 2023). Comparative pangenome analysis of *Sphingobium* spp. further indicated that these glycoside hydrolase genes are not ubiquitously present across all *Sphingobium* strains, but they are specifically enriched in strains isolated from tomato roots or α-tomatine-treated soils (Nakayasu et al., 2023), consistent with other PSM-catabolizing genes in the plant rhizosphere (Aoki et al., 2024; Shimasaki et al., 2021; Thoenen et al., 2023). Although α-tomatine-degrading bacteria have been identified among tomato root-associated microorganisms, the ecological significance of this metabolic capability remains poorly understood. In particular, whether and how α-tomatine catabolism contributes to bacterial adaptation within the tomato rhizosphere and bacterial plant growth promotion remain unknown.

Here, we explored how the ability of bacteria to catabolize PSMs provides advantages during the adaptation and functioning of root-associated bacteria in host plants. To investigate this, we generated a gene-disruption mutant of the glycoside hydrolase genes in *Sphingobium* sp. RC1, and assessed the contribution of this metabolic capacity to bacterial growth, root colonization, and plant responses. Through the integration of transcriptomic analyses, root colonization assays, and plant growth experiments, our results provide evidence that the ability to catabolize α-tomatine supports the persistence of *Sphingobium* sp. RC1 in the tomato rhizosphere and modulates host plant responses to bacterial colonization. These findings highlight the potential importance of PSM catabolism as a functional trait that shapes the assembly and activity of commensal bacteria in plant root environments.

## Materials and Methods

### Chemicals, plant materials, and microbial strains

α-Tomatine was purchased from Tokyo Chemical Industry Co., Ltd (Tokyo, Japan). Tomatidine (hydrochloride) was purchased from Cayman Chemical (Ann Arbor, MI, USA). All other chemicals were purchased from Wako Pure Chemical Industries Ltd. or Nacalai Tesque Inc., unless otherwise stated. Tomato seeds (*Solanum lycopersicum* cv. Micro-Tom) were purchased from Inplanta Innovations Inc. (Kanagawa, Japan). Tomato seeds were soaked in 70% ethanol for 1 min and then in 5-times-diluted kitchen bleach (6% sodium hypochlorite, Kao Corporation) for 15 min for sterilization. Seeds were rinsed 5 times with sterile water, and nine seeds on average were sown on Murashige and Skoog medium agar in a plant box, which was placed in an incubation chamber (25 °C, 16 h light/8 h dark conditions). Five-week-old tomato seedlings were rinsed with sterile water to remove Murashige and Skoog agar medium and were transplanted into pots filled with sterilized vermiculite. *Sphingobium* sp. RC1 isolated from tomato roots (Nakayasu, et al., 2023) was cultured in lipid tryptone yeast extract glucose medium (Bai et al., 2015) at 28 °C, 180 rpm for 2 days to reach the exponential growth phase.

### Inoculation with *Sphingobium* sp. RC1 to tomato roots

*Sphingobium* sp. RC1 was cultured in liquid tryptone yeast extract glucose medium at 28 °C and 180 rpm for 2 days. The cultured bacteria were collected by centrifugation at 3,500 × g for 10 min and washed twice with 0.87% NaCl water. OD_600_ was adjusted to 1.0, and 1.78 mL of the bacteria was inoculated around the base of tomato plants. As a nutrient source for tomato, 13.22 mL of autoclaved sterile water containing 0.02% (w/v) Otsuka House No. 1 and No. 2 standard nutrients (Otsuka Chemical Co., Osaka, Japan) was added to each pot. Tomato seedlings grown on agar medium for 5 weeks were transplanted into pots containing sterilized vermiculite supplemented with a hydroponic nutrient solution. The plants were then grown in an incubator (25 °C, 16 h light/8 h dark) for 2 weeks, and the plants were sampled and growth was evaluated. To prevent microbial contamination from the external environment, tomato plants were grown under strictly axenic conditions in a closed cultivation system. Shoot length and root length was measured using ImageJ software. In a separate experiment, to assess the feasibility of aseptic plant cultivation in γ-irradiated field soil, three-week-old tomato seedlings were transplanted into plant cultivation pots containing a 1:1 mixture of γ-irradiated field soil and vermiculite and grown for an additional 3 weeks. After cultivation, soil samples were suspended in sterile water at a ratio of 1:10 (w/v). Aliquots (100 μL) of the undiluted suspensions of sterilized soil and the 10⁻⁴ dilutions of non-sterilized soil suspensions were spread onto LB agar, and the plates were incubated at 28 °C for 2 days to assess microbial contamination (Fig. S1).

### RNA-seq and transcriptome analysis

RNA was extracted from the leaves and roots of tomato plants grown for 2 weeks with or without *Sphingobium* sp. RC1 inoculation, using the RNeasy Mini Kit (QIAGEN), according to the manufacturer’s protocol. DNase treatment was performed using the RNase-Free DNase Set (QIAGEN), according to the manufacturer’s protocol. RNA was dissolved in 40 µL of RNase-free water, and the concentration was measured using a Qubit fluorometer with the Qubit-iT dsRNA BR Assay Kit (Invitrogen). The samples were then stored at -80 °C until use. RNA-seq libraries were prepared using 500 ng of total RNA according to the Lasy-Seq v1.1 protocol (Kamitani et al., 2019). The libraries were sequenced using HiSeqX Paired-end 150 + 150bp (Illumina), as described previously. Raw read data were quality controlled by removing low-quality bases using Trimmomatic (Bolger et al., 2014) with default parameters. The trimmed reads were aligned to the tomato genome reference (Solanum_lycopersicum.SL3.0 assembly; https://plants.ensembl.org/index.html) using STAR v2.7.0fs (Dobin et al., 2013). Gene expression levels were estimated as transcripts per million (TPM) (Wagner et al., 2012) using RSEM v1.3.1 (Li & Dewey, 2011) with default parameters. The transcriptome dataset supporting the results of this study is publicly available at the DNA Data Bank of Japan (https://www.ddbj.nig.ac.jp) (DRA026121). Principal component analysis (PCA) was performed using the whole transcriptome dataset (12,518 genes; TPM > 10) after removing genes with low expression. Furthermore, differentially expressed genes (DEGs) were analyzed. DEGs analysis was performed using DESeq2 in R. Gene-level count data generated using RSEM were used for differential expression analysis. Genes with a maximum TPM value greater than 10 in at least one sample within the corresponding tissue dataset were retained for subsequent analysis. Leaf and root samples were analyzed separately. DEGs between RC1-inoculated and non-inoculated WT tomato plants were identified using a negative binomial generalized linear model implemented in DESeq2. Statistical significance was assessed using the Wald test, and P-values were adjusted for multiple testing using the Benjamini–Hochberg method. Genes with an adjusted P-value < 0.01 were considered significantly differentially expressed. In addition, BioMart was used to perform gene ontology (GO) enrichment analysis using GO information of tomato genes obtained from the Ensembl Plants database

### Plasmid construction and generation of gene knockout mutants

All constructions and primers used in this study are listed in Dataset. S8. Constructs were generated using the pK18mobsacB vector. Genomic DNA fragments containing genes GH3-4 and GH39-1 were amplified by PCR using DNA extracts from *Sphingobium* sp. RC1 as templates. The pK18mobsacB vector was linearized by inverse PCR, and the purified inserts were assembled into the vector using the In-Fusion cloning system (Takara Bio) according to the manufacturer’s protocol. The reaction was carried out at 50 °C for 20 min. The resulting constructs were introduced into *Escherichia coli* DH5α by transformation by heat-shock transformation. Briefly, the cells were incubated on ice for 30 min, subjected to heat shock at 42 °C for 45 s, and immediately returned to ice for 2 min. The cells were then recovered in pre-heated LB medium at 37 °C for 45 min before plating onto selective agar medium. RC1 precultured in 50 mL tryptone yeast extract glucose medium reached OD_600_ = 0.69 and was collected by centrifugation (3,500 × g, 10 min). The cells were washed twice with ice-chilled 10% glycerol and suspended in 100 µL of 10% glycerol, as described previously (Saito et al., 2006). One µg of plasmid (pK18mobsacB_ΔGH3-4_GH39-1) was added to the cell suspensions and introduced into the cells by electroporation at 10 µF, 2.5 kV, and 5.2 s in a 0.2 cm slit cuvette. The cells were cultured in 400 µL of tryptone yeast extract glucose medium at 28 °C with shaking for 2 hours, and then plated on agar medium containing tryptone yeast extract glucose supplemented with 5 µg/mL kanamycin, and incubated at 28 °C for 4 days. PCR was performed using SacB-specific primers (SacB_Fw, SacB_Rv) to confirm the presence of the plasmid-inserted RC1 colonies. Positive colonies were subcultured on tryptone yeast extract glucose supplemented with 5 µg/mL kanamycin. The subcultured strains were then inoculated into 2 mL of liquid medium containing tryptone yeast extract glucose medium and cultured at 28 °C and 180 rpm for 3 d. The culture solution was then subjected to a serial dilution process, with the solution being diluted 10^5^-fold. The diluted solution was plated on tryptone yeast extract glucose (10% w/v sucrose) and subsequently cultured at 26 °C for 1 week. PCR analysis was performed using the following primers (GH3-4_Fw, GH3-4_Rv, GH39-1_Fw, GH39-1_Rv, GH3-4-GH39-1_Fw, GH3-4-GH39-1_Rv) to select candidate colonies that had a deletion of the target gene.

### Measurements of α-tomatine-degrading activities using resting cells

Bacterial strains were cultured overnight at 28 °C in 20 ml of tryptone yeast extract glucose medium at 28 °C for 2 days. Bacterial cells were collected by centrifugation at 3,500 × g for 10 min and washed twice with mineral salt (MS) medium. Bacterial pellets were resuspended in 2 mL MS medium supplemented with α-tomatine at a concentration of 50 µM and incubated for 0.5, 1, 3, 6, 12, 24, 36, or 48 h; at each time point, 100 µL of the bacterial suspension was collected, and the reaction was stopped by adding 100 µL methanol. The reaction mixture was filtered through a 0.2 µm Minisart RC4 filter (Sartorius, Göttingen, Germany) and stored at - 30 °C until liquid chromatography–mass spectrometry (LC-MS) analysis. α-Tomatine was analyzed using an Acquity ultra-high-performance liquid chromatography (HPLC) H-Class/Xevo TQD system (Waters). Samples were injected into Acquity UPLC BEH C18 columns (1.7 μm, 2.1 50 mm; Waters) at 40 °C. The mobile phases were water containing 0.1% (v/v) formic acid (solvent A) and acetonitrile (solvent B). The elution programs were set as 10–90% solvent B from 0 to 10 min (linear gradient), 90% solvent B from 10 to 12 min, 100% solvent B from 12 to 16 min, and 10% solvent B from 16 to 21 min. The flow rate was 0.2 mL min^−1^. Mass spectra were acquired using the positive electrospray ionization mode with the following settings: cone voltage, 30 V; capillary voltage, 3.15 kV; source temperature, 150 °C; desolvation gas temperature, 400 °C; and nebulizer and desolvation N_2_ gas flow rates, 50 and 800 L h^−1^, respectively. α-Tomatine was detected using selected ion recording modes at 1034.7. Data analysis was performed using MassLynx v.4.1 software (Waters). The content of α-tomatine was estimated based on the peak areas compared with those in the calibration curves constructed using known concentrations of authentic compounds.

### In vitro bacterial growth assay

RC1 and RC1 Δ*gh*3-4 Δ*gh*39-1 (hereafter referred to as RC1 Δ*gh*) were cultured in tryptone yeast extract medium for 48 h at 28 °C with shaking at 180 rpm. The cultures were washed twice with 0.87% NaCl water, diluted, and adjusted to an OD_600_ of 0.02 in tryptone yeast extract medium. α-Tomatine and tomatidine were dissolved in methanol, sterilized by filtration, and added to the growth medium to achieve concentrations of 500 and 1000 µM. The resulting media were mixed with bacterial cultures at a 1:1 (v/v) ratio and dispensed into a 96-well microplate for bacterial growth assays, yielding final nominal concentrations of 250 µM (Low) and 500 µM (High). Growth curves were monitored at a wavelength of OD_600_ nm at 90-min intervals at 28 °C using a Synergy HTX (BioTek Instruments, USA), as described previously (Aoki et al., 2024). For statistical analysis, we calculated the area under the curve (AUC) for each sample (AUC of the x-axis for 0-96 h and y-axis for OD_600_) and normalized it to that of the control (start time point). For the growth assays with α-tomatine as the sole carbon source, the overnight cultures were washed and diluted in MS medium containing 1 g/L K_2_HPO_4_, 1 g/L KH_2_PO_4_, 0.04 g/L MgSO_4_**·**7H_2_O, 0.004 g/L FeCl_3_, or in minimal medium containing 3 g/L K_2_HPO_4_, 1 g/L KCl, 0.1 g/L MgSO_4_**·**7H_2_O, Yeast Extract 0.5 g/L, pH 7.0 and adjusted to an OD_600_ of 0.01. The medium was supplemented with α-tomatine, tomatidine, or glucose at final concentrations of 500 µM, 926 µM, and 4167 µM, respectively. The concentrations were adjusted to provide equivalent amounts of carbon across the three compounds, based on the number of carbon atoms per molecule.

### Bacterial colonization experiments

For bacterial colonization assays, AgriPot (Plant Box) growth containers (Biomedical Science Co., Ltd., Tokyo, Japan) were filled with 135 mL of sterile vermiculite supplemented with 13.22 mL of Otsuka hydroponic solution (Nakayasu et al., 2021). Five-week-old tomato seedlings grown on MS agar were aseptically placed in vermiculite, and 1.78 mL of bacterial isolate resuspensions diluted in sterile water at OD_600_ = 1.0 was inoculated around the base of tomato plants. The total bacterial inoculum was adjusted to be equivalent across all treatments. For dual inoculation, RC1 WT and the RC1 Δ*gh* were mixed at a 1:1 ratio while maintaining the same total inoculum density as in the single-inoculation treatments. Plants were placed in an incubation chamber (25 °C, 16 h light/8 h dark conditions) for 10 days. For the dual-inoculation treatments, equal volumes of each normalized culture were mixed prior to addition to the vermiculite. Tomato plants were aseptically collected to 25 mL tubes containing 10 glass beads and 10 mL of MgCl_2_ using sterilized tweezers. The tubes were ultrasonicated for 5 min and vortexed for 10 s three times to remove the bacteria attached to the root surface into the solution. The roots were then weighed. The solution was serially diluted and plated on tryptone yeast extract agar medium, and the number of colonies was counted.

### Co-inoculation assay using a pseudo-rhizosphere system

The Agripot was filled with sterilized Toyoura sand. Co-inoculation was performed by adding 30 mL of sterilized water and 6 mL each of RC1 and RC1 Δ*gh*, which had been adjusted to OD_600_ = 0.5 with sterile water, to the Toyoura sand. The soil and bacteria were mixed using a sterilized spoon. A mullite ceramic tube was inserted into the center, and 1 mL of the artificial root exudate (ARE) consisted of primary metabolites such as glucose, fructose, sucrose, citric acid, lactic acid, malic acid, succinic acid, cysteine, L-alanine, L-arginine, L-glutamic acid, L-serine, KH_2_PO_4_ (Schulz-Bohm et al., 2015) or ARE with α-tomatine at a concentration of 4 mM was added to the tube, as described previously (Takamatsu et al., 2023). The Agripot was covered with aluminum foil and incubated at 25 °C. A solution of ARE alone or ARE supplemented with α-tomatine was added to the ceramic tube every two days. The sand was sampled 5 mm away from the artificial root at four independent points using a sterile cork borer. The samples were suspended in sterile water, serially diluted, and plated on tryptone yeast extract glucose agar medium. Colonies formed on the agar medium were examined by PCR using the primers GH3-4_GH39-1_Fw and GH3-4_GH39-1_Rv with 10 randomly selected colonies from each sampling point.

### Assay of auxin production

RC1 and RC1 Δ*gh* were precultured in 2 mL of tryptone yeast extract medium for 48 h at 28 °C with shaking at 180 rpm. A bacterial suspension was added to 20 mL of tryptone yeast extract medium containing 100 mg/L L-tryptophan and incubated at 28 °C and 180 rpm/min for 48 h. Bacterial suspension of 10 ml was used for the assay. Bacterial pellet was removed, and the suspension was collected by centrifugation (3,500 × g, 10 min). Equal amount of the bacterial suspension and Salkowski’s colorimetric solution (490 µL of 35% HCIO_4_, and 10 µL of 0.5 mol/L FeCl_3_) were added for each sample of color reaction and placed in the dark for 30 min at room temperature. The color intensity was measured at 492 nm in a spectrophotometer and the standard curve of indole-3-acetic acid was used for the quantification of indole-related compounds, as described previously (Liu et al., 2025; Rodrigues et al., 2008). Background absorbance was corrected by subtracting the absorbance of medium supplemented with L-tryptophan.

## Results

### Promotion of tomato root growth by inoculation with *Sphingobium* sp. RC1

We previously isolated *Sphingobium* sp. RC1, which has the ability to degrade α-tomatine from tomato roots (Nakayasu, et al., 2023). To examine the effect of RC1 on tomato growth, tomato seedlings transplanted into sterile vermiculite were inoculated with RC1. Inoculation with RC1 resulted in a significant increase in root elongation compared with the uninoculated controls (Fig. 1a). This inoculation resulted in an increase in the main root length, while no significant differences were observed in shoot fresh weight and shoot length (Fig. 1b).

**Fig. 1.**
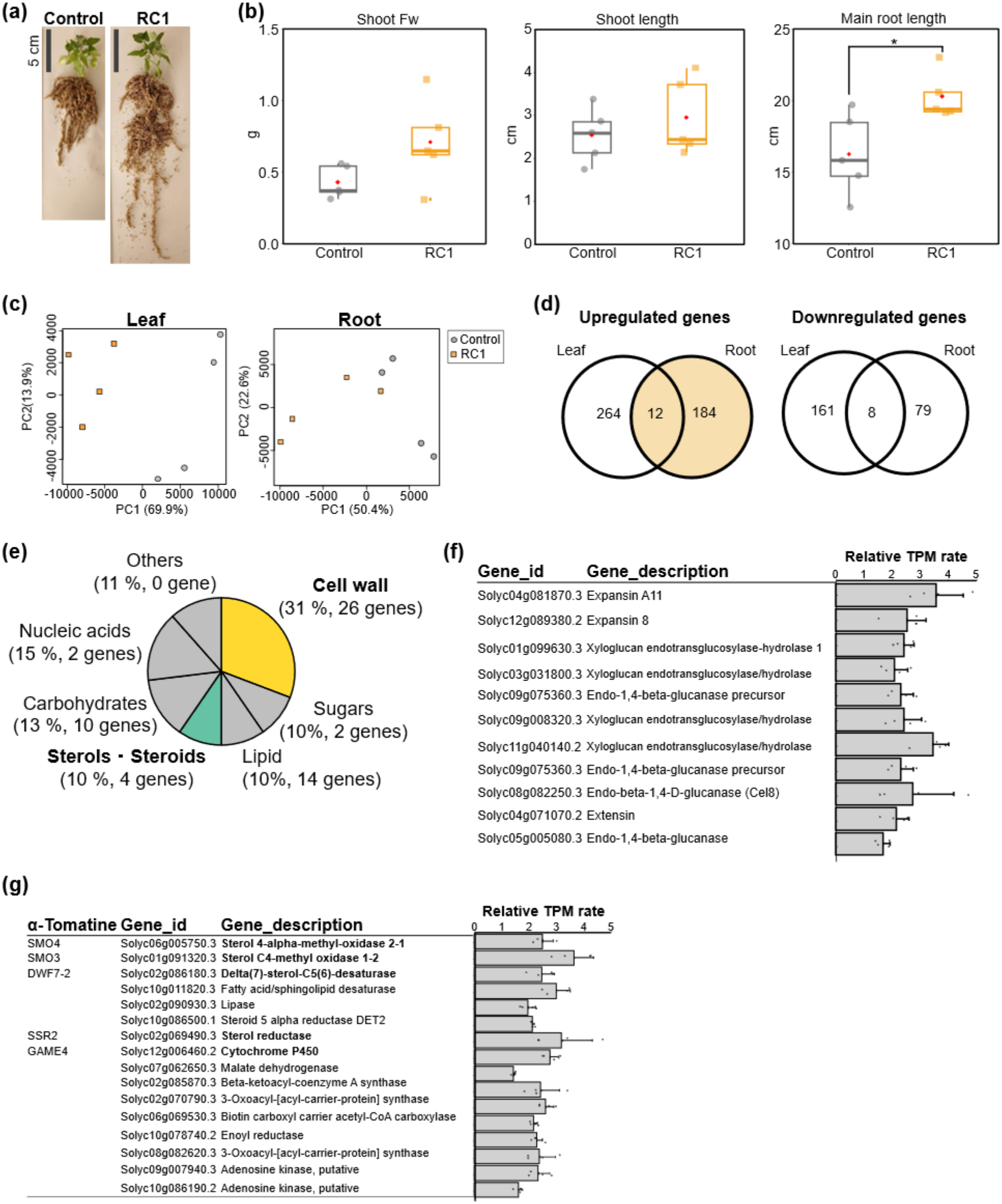
Effect of *Sphingobium* sp. RC1 on tomato growth. (a) Representative images showing the growth of tomato under the closed sterile conditions. (b) Quantification of morphological changes observed in panel A. Comparison of control and RC1 inoculant tomatoes. Statistically compared using *t-tests* (asterisks denote significance: *P* < 0.05*). Error bars represent ± SD; *n* = 5 independent samples. (c) Tomato leaf and root transcriptome response to RC1. PCA of transcriptomes under control or RC1 inoculant tomato tissues. Circle symbols represent the non-inoculated samples, whereas square symbols denote the inoculated control, indicating significant differences between transcriptomic states were detected by one-way ANOVA of PC1 scores (leaf: *P* = 0.0010; root: *P* = 0.0206). (d) Transcripts were filtered for significance (FDR<0.01), resulting in the selection of 460 upregulated and 248 downregulated genes by RC1 inoculation. (e) Pie chart of 52 GO terms categories. (f) Genes coding for cell wall-related enriched GO terms that were upregulated in tomato roots after RC1 inoculation. Error bars represent + SD; *n* = 4 independent samples. (g) Genes coding for sterol and steroid related enriched GO terms that were upregulated in tomato roots following inoculation with RC1. Error bars represent + SD; *n* = 4 independent samples.

To characterize the transcriptional responses of tomato plants to RC1 inoculation, we conducted RNA-seq analysis of both leaves and roots following inoculation with RC1 (Dataset. S1, 2). PCA of the transcriptomes revealed a distinct separation between inoculated and uninoculated samples on both leaves and roots (Fig. 1c), as confirmed by one-way analysis of variance (ANOVA). DEGs analysis revealed that 196 genes were induced in tomato roots inoculated with *Sphingobium* sp. RC1 (Fig. 1d, Dataset. S3, 4). In leaves of inoculated plants, GO enrichment analysis of these 276 genes revealed significant enrichment of GO terms related to nucleic acid under the inoculated condition (Dataset. S5). In roots, GO terms related to cell wall-associated processes, including cell wall, glucan, and cellulose were enriched in the inoculated condition these terms accounted for 31% of the enriched GO terms (Fig. 1e, Dataset. S5). Genes encoding these GO terms were analyzed, and it was shown that the expression of expansin, which has been reported to be involved in loosening of the cell wall (Cosgrove, 2000, 2024), and genes related to glucan, a component of the primary cell wall (Cosgrove, 2005), was induced in inoculated roots (Fig. 1f). These transcriptional changes suggest a possible association between cell wall remodeling and the enhanced root growth observed following RC1 inoculation.

In addition to cell wall–associated categories, several genes related to steroidal glycoalkaloid metabolism showed increased expression in RC1-inoculated roots (Fig. 1g). Based on this observation, we further examined the expression of genes involved in α-tomatine biosynthesis. RC1 inoculation significantly increased the expression of genes in the cholesterol biosynthesis pathway, including *sterol side chain reductase 2* (*SSR2*), *sterol methyl oxidase 3* (*SMO3*), *SMO4*, and *DWARF7-2* (*DWF7-2*) in tomato roots. Moreover, the expression of four core steroidal glycoalkaloid biosynthetic genes (glycoalkaloid metabolism genes; *GAME4*, *GAME6*, *GAME11*, and *GAME12*) was also significantly increased (Fig. S2a, b, Dataset S6). These results suggest that RC1 inoculation enhances α-tomatine biosynthesis in tomato roots. The cellular concentration of α-tomatine in the roots showed no statistically significant difference compared to the non-inoculated control (Fig. S2c), suggesting degradation by RC1, or increased secretion of newly synthesized α-tomatine into the rhizosphere.

To assess whether RC1 inoculation induced transcriptional responses typically associated with pathogen recognition, we analyzed genes annotated with defense-related GO terms, including defense response and defense response to bacterium (GO:0006952, GO:0009816). Only a small number of genes in these categories showed significant changes in expression following RC1 inoculation (Fig S3, Dataset S7), indicating that RC1 inoculation does not trigger a typical defense response.

### Construction of gene-disrupted bacterial mutant and characterization

To examine whether the α-tomatine-degrading activity of *Sphingobium* sp. RC1 contributes to root adaptation and growth promotion, we generated a gene-disrupted mutant deficient in the α-tomatine glycosyl hydrolase genes. Glycosyl hydrolases GH3-4 and GH39-1 remove the outermost sugar chains of xylose and glucose in the tetrasaccharide moiety (β-lycotetraose) of α-tomatine (Fig. S4b). Given that *gh3-4* and *gh39-1* are located adjacently on the RC1 chromosome, we developed a mutant lacking these two genes, designated RC1 Δ*gh* (Fig. S4a, c-e).

We evaluated the α-tomatine degradation activity of wild-type RC1 and the RC1 Δ*gh* strain. Wild-type RC1 completely degraded α-tomatine within 3 h, whereas the RC1 Δ*gh* strain did not initiate degradation until 6 h. The RC1 Δ*gh* strain began degrading α-tomatine after 6 h, likely because of the induction of other glycosyl hydrolases capable of degrading α-tomatine. Although α-tomatine degradation activity was not entirely disrupted in the RC1 Δ*gh* strain, its degradation capacity was significantly reduced compared to that of the wild-type strain. Tomatidine was transiently detected within the first 3 h in both the wild-type RC1 and RC1 Δ*gh* cultures, followed by a rapid decline. These results suggest that while RC1 Δ*gh* is impaired in the initial deglycosylation of α-tomatine, its downstream metabolic capacity to catabolize tomatidine remains unaffected (Fig. 2a).

**Fig. 2.**
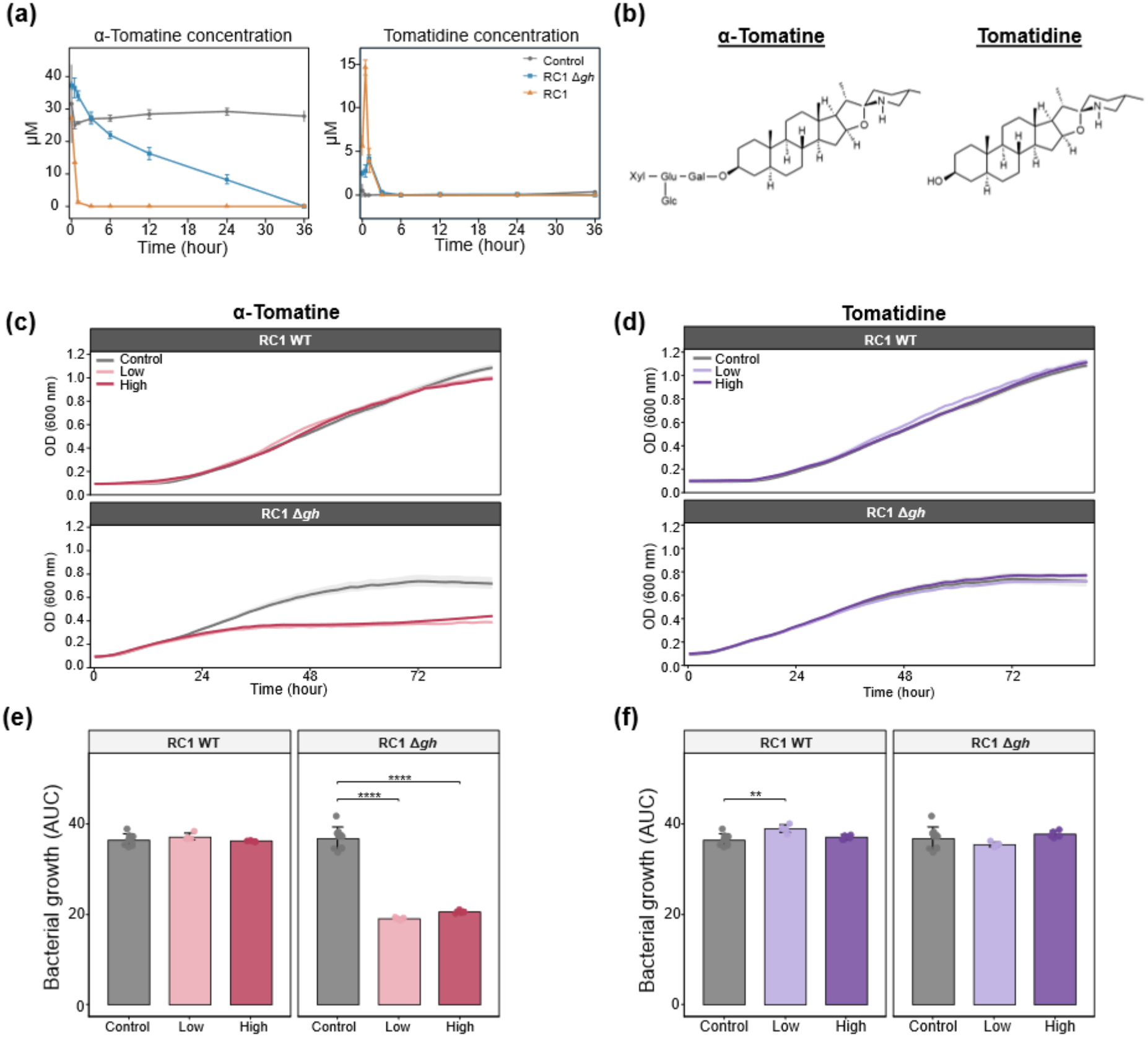
Phenotypic evaluation of RC1 wild-type and RC1 Δ*gh* in response to α-tomatine and tomatidine. (a) α-Tomatine degradation assay of RC1 strains. Orange line show RC1 wild-type, and blue line show RC1 Δ*gh.* Error bars represent ± SD (*n* = 3). (b) Structure of α-tomatine and tomatidine. (c) Tolerance of RC1 to α-tomatine. Growth curves (optical density vs time) of RC1 wild-type and RC1 Δ*gh*. Gray line indicates positive control, pink line indicates the low condition, and red line indicates the High condition. The Low and High conditions correspond to media prepared with nominal α-tomatine concentrations of 250 and 500 µM, respectively, prior to filter sterilization. (d) Tolerance of RC1 to tomatidine. Growth curves (optical density vs time) of RC1 wild-type and RC1 Δ*gh*. Gray line indicates positive control, pink line indicates the low condition, and red line indicates the High condition. The Low and High conditions correspond to media prepared with nominal tomatidine concentrations of 250 and 500 µM, respectively, prior to filter sterilization. (e) Bar graphs of AUC from growth curves depicted in (c). Error bars represent ± SD (*n* = 4). Statistically compared using Tukey HSD test (asterisks denote significance: *P* < 0.01**, 0.0001****). (f) Bar graphs of AUC from growth curves depicted in (e). Error bars represent ± SD (*n* = 4). Statistically compared using Tukey HSD test (asterisks denote significance: *P* < 0.01**).

α-Tomatine exhibits toxicity attributable to its amphipathic properties (You & van Kan, 2021). The growth of both the RC1 wild-type and RC1 Δ*gh* strains was assessed in a growth medium supplemented with α-tomatine. The RC1 wild-type and RC1 Δ*gh* strains showed no significant difference in growth under control conditions (Fig. S5). The RC1 wild-type strain demonstrated comparable growth irrespective of α-tomatine supplementation, whereas the RC1 Δ*gh* strain exhibited significant growth inhibition depending on the α-tomatine (Fig. 2c, e). Tomatidine lacks a sugar chain and does not function as a surfactant; consequently, the growth of both RC1 wild-type and RC1 Δ*gh* was not inhibited under conditions containing tomatidine (Fig. 2d, f). Furthermore, we investigated whether α-tomatine served as a carbon source for these bacteria. Upon the addition of α-tomatine in a minimal medium, the RC1 wild-type strain displayed growth similar to that of the glucose-supplemented positive control, whereas the growth of RC1 Δ*gh* was markedly diminished compared to the positive control (Fig. 3a,b). Both bacteria utilized the sugars constituting α-tomatine, glucose, galactose, and xylose, as carbon sources (Fig. S6). Due to the limited solubility of α-tomatine and tomatidine in the assay medium, the initial increase in OD_600_ reflects background turbidity caused by the substrates themselves rather than bacterial growth. Collectively, these findings suggest that α-tomatine-degrading activity is crucial for mitigating the toxicity of α-tomatine, and that the sugar moiety of α-tomatine can be utilized as a carbon source by *Sphingobium* sp.

**Fig. 3.**
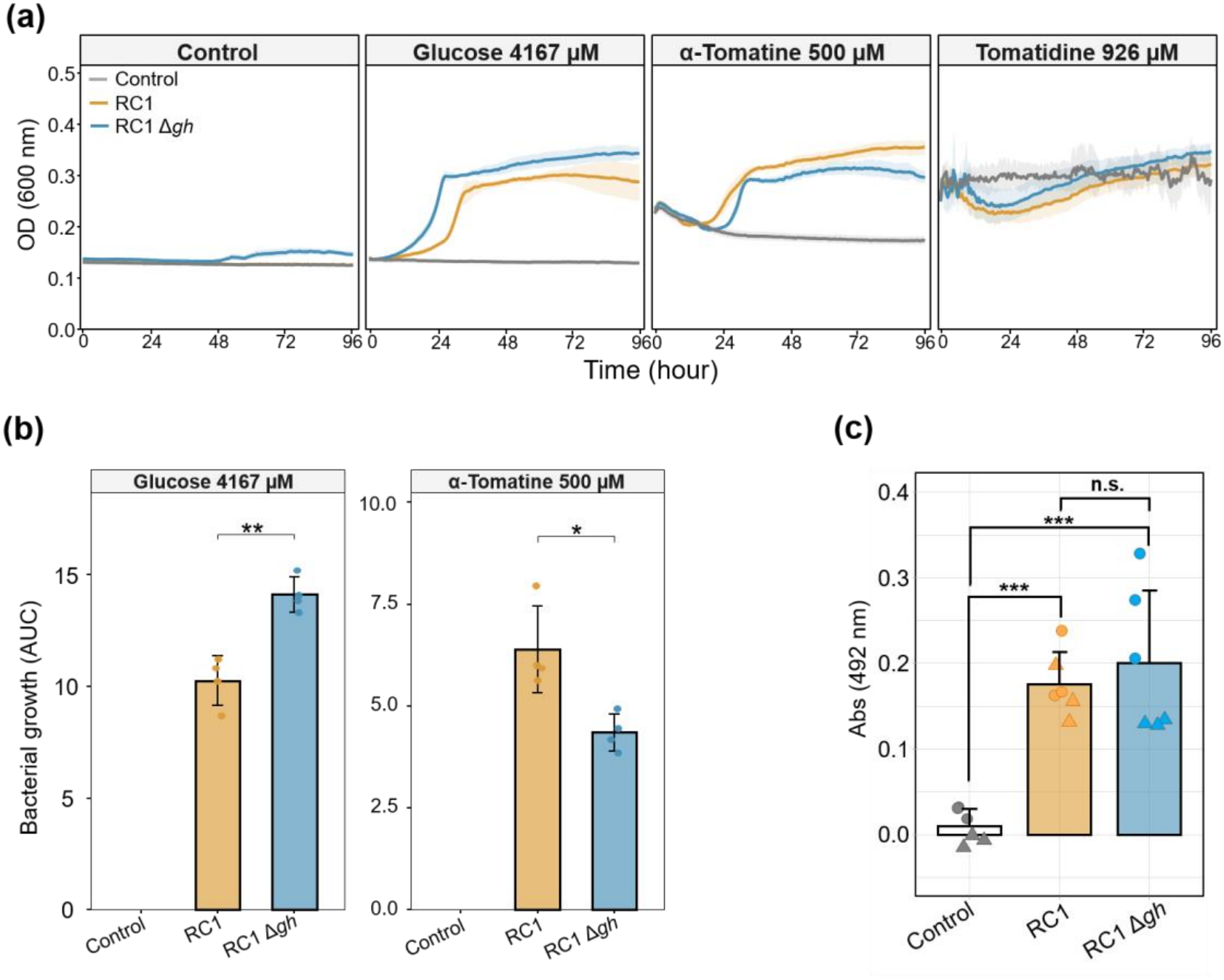
Phenotypic evaluation of RC1 wild-type and RC1 Δ*gh.* (a) Growth of RC1 wild-type and RC1 Δ*gh* treated with glucose, α-tomatine, or tomatidine as the sole carbon source. (b) Bar graphs of AUC from growth curves depicted in (a). Error bars represent ± SD (*n* = 4). Statistically compared using Tukey HSD test (asterisks denote significance: *P* < 0.05*, 0.01**). (c) In vitro assay of auxin production for *Sphingobium* sp. RC1. Absorbance was measured at 492 nm. The growth medium supplemented with L-tryptophan was used as the negative control. Two independent experiments were performed, with circles and triangles representing the first and second experiments, respectively. Data from both experiments were pooled for statistical analysis. Error bars represent ± SD (*n* = 6) for each condition. Statistically compared using Tukey honest significant difference test (asterisks denote significance: *P* < 0.001***, n.s. denote not significant).

Given that RC1 inoculation led to changes in root growth, we assessed the bacterial characteristics responsible for this effect. KEGG pathway analysis identified that RC1 encompasses genes involved in the IAA biosynthesis pathway, and their expression was upregulated following α-tomatine treatment (Nakayasu, et al., 2023). We verified whether RC1 and RC1 *Δgh* synthesize indole-related compounds. Upon the addition of tryptophan to the medium, RC1 was observed to produce indole-related compounds. Moreover, the quantity of indole-related compounds synthesized by RC1 *Δgh* was comparable (Fig. 3c).

### Root colonization by *Sphingobium* sp. RC1 and its mutant

Next, we investigated whether the catabolic capacity of α-tomatine in *Sphingobium* sp. affected root colonization. We performed inoculation of single-strain on tomato roots grown in γ-ray sterilized soil inoculated with either the wild-type or RC1 Δ*gh* strain (Fig. 4a). It was shown that the colonization of RC1 Δ*gh* strain was reduced compared with RC1 wild-type, albeit not statistically significant (Fig. 4b). Due to the biological variability associated with root colonization, and to directly examine the effect of α-tomatine in the rhizosphere, we utilized a previously established pseudo-rhizosphere system (Takamatsu et al., 2023). We hypothesized that the ratio of the RC1 wild-type to RC1 Δ*gh* would be higher in the soil around α-tomatine-exuding artificial roots compared to the control when both the RC1 wild-type and RC1 Δ*gh* were inoculated. Indeed, the ratio of the RC1 wild-type to RC1 Δ*gh* was significantly higher in the rhizosphere supplemented with both α-tomatine and ARE than in that supplemented with ARE alone (Fig. 4c). Overall, these findings suggest that the α-tomatine-catabolizing ability of *Sphingobium* sp. provides an advantage for colonizing α-tomatine-accumulating environments, such as the tomato rhizosphere.

**Fig. 4.**
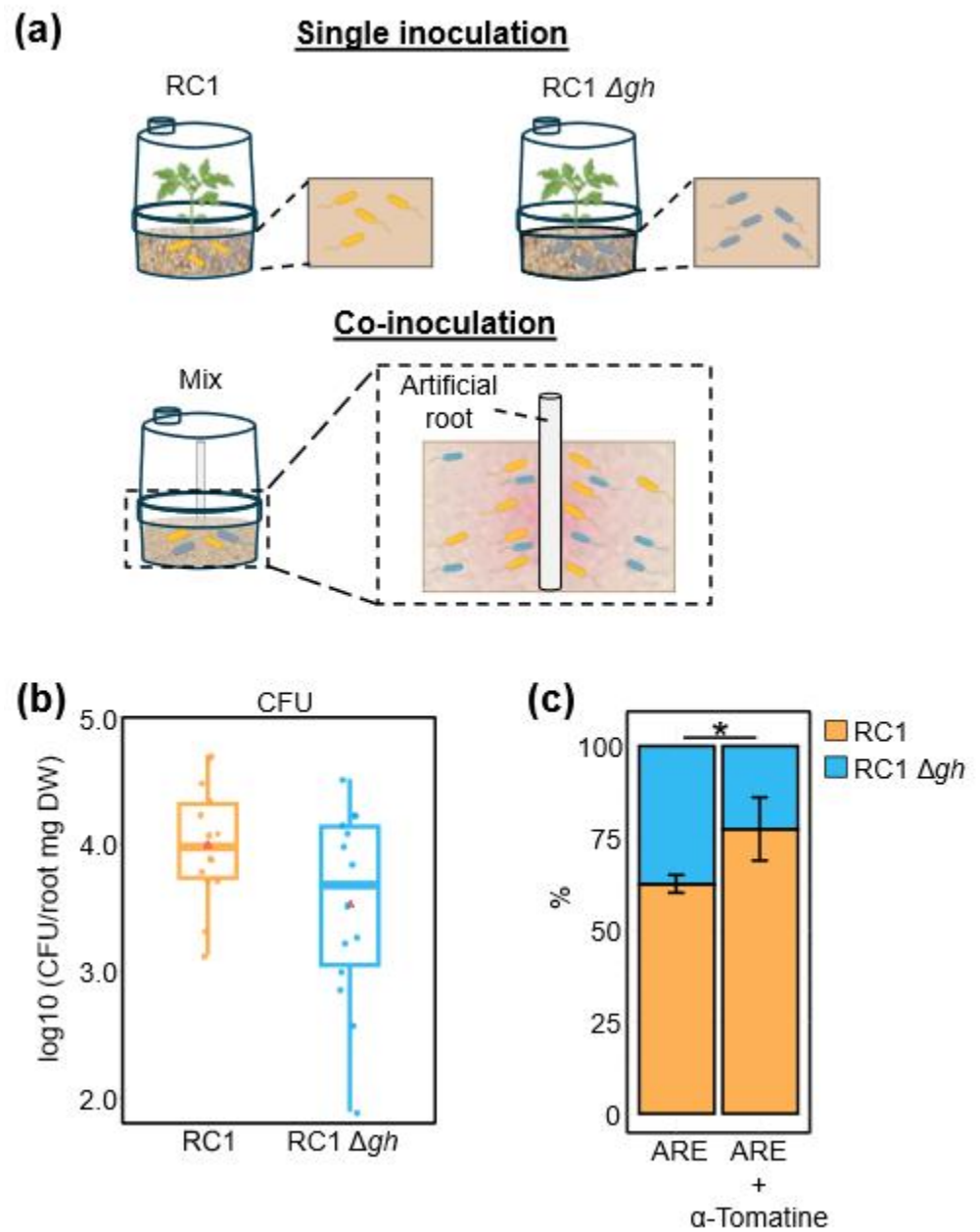
Colonization of RC1 wild-type and RC1 Δ*gh* in the tomato rhizosphere. (a) Schematic of the experimental system used for the colonization assays. Single inoculations were performed using whole plants, whereas co-inoculation experiments were conducted in an artificial root system. (b) Tomato plants were grown in sterilized soil under controlled conditions. Root colonization of tomato plants by RC1 wild-type and RC1 Δ*gh*. Tomato plants were grown in sterilized soil under controlled conditions. Data are presented as mean CFU ± SD of *n* = 14 (RC1 wild-type) or *n* = 13 (RC1 Δ*gh*) biological replicates*, n* = 3 technical replicates. Statistically compared using Welch’s *t* test; not significant. Boxplots indicate the median and interquartile range (IQR), and red triangles represent the mean. CFU values were log10-transformed prior to statistical analysis. Statistical significance was assessed using Welch’s t-test: *P* = 0.058; Cohen’s *d* = -0.76). (c) Colonization assay of co-inoculant of RC1 wild-type and RC1 Δ*gh.* Graphs of colonization report the ratio of each bacterium (*n* = 40). Statistically compared using Fisher’s exact test (asterisks indicate significance: *P* < 0.05*). Bars represent the mean proportion ± SE of four independent plots (10 individuals per plot).

### Effect of *Sphingobium* Δ*gh* inoculation on tomato growth

To investigate whether the α-tomatine-degrading and colonization abilities of RC1 are related to its effects on tomato growth, we compared the growth of tomato plants inoculated with either the RC1 wild-type or the RC1 Δ*gh* strain. Similar to the inoculation test using RC1 wild-type, no significant differences were observed in shoot fresh weight or shoot length. In contrast, only inoculation with RC1 wild-type resulted in a significant increase in main root length compared with the control, whereas the RC1 Δ*gh* strain did not show such an effect (Fig. 5).

**Fig. 5.**
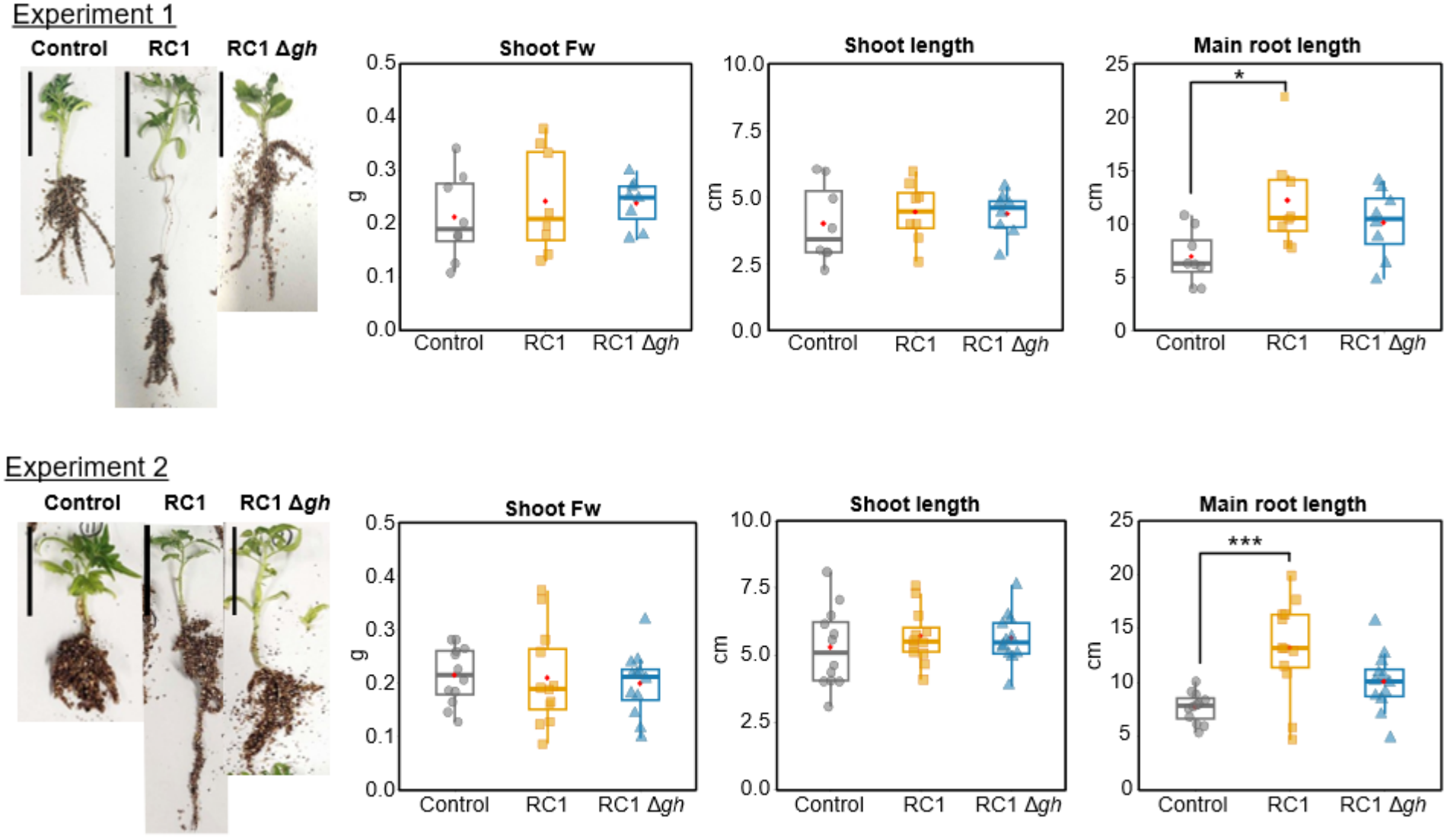
α-Tomatine degradation capacity of RC1 wild-type is essential for inducing tomato root growth promotion. Quantification of morphological changes observed in shoot length and shoot fresh weight and main root length. The main root length of tomato showed differences between the control, RC1 wild-type inoculant, and RC1 Δ*gh* inoculant conditions. Results from two independent experiments are shown separately, with Experiment 1 in the upper panels and Experiment 2 in the lower panels. Each condition *n* = 8 or 12. Statistically compared using Tukey HSDtest (asterisks denote significance: *P* < 0.001***).

## Discussion

In this study, using tomato and *Sphingobium* as a model, we demonstrated that tomato root-associated *Sphingobium*, enriched by the steroidal glycoalkaloid α-tomatine, promotes tomato root growth in a manner that depends on its capacity to catabolize α-tomatine (Fig. 6). Our findings advance a conceptual framework in which the catabolism of PSMs functions as a crucial ecological trait facilitating the persistence and enrichment of specific commensal bacteria in the rhizosphere.

**Fig. 6.**
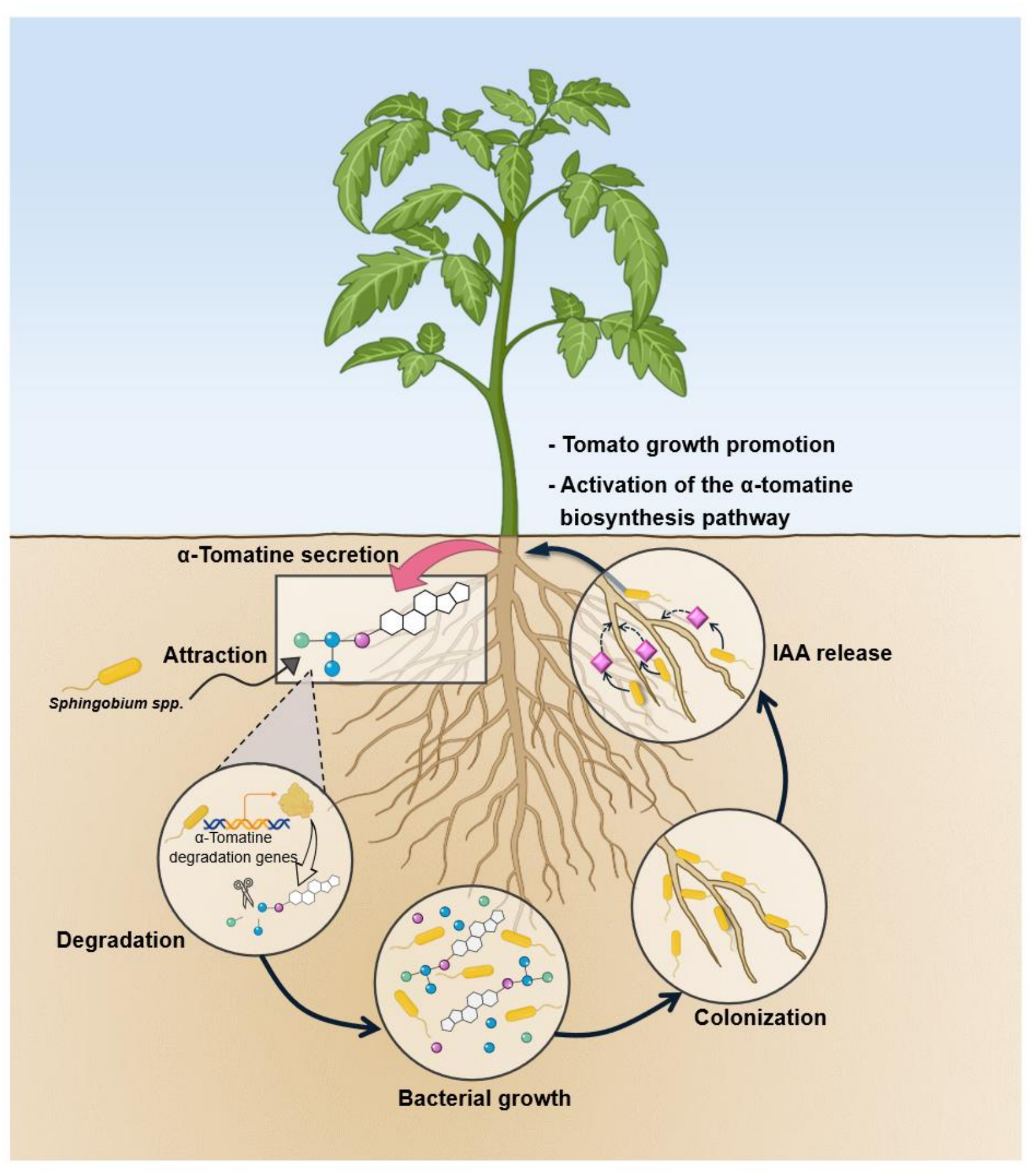
A conceptual model indicating that the α-tomatine degradation capacity of *Sphingobium* spp. enables colonization of the tomato rhizosphere by *Sphingobium*, ultimately leading to growth promotion in the host plant. The metabolic capacity of α-tomatine allows *Sphingobium* to grow and colonize the tomato rhizosphere environment, driven by α-tomatine detoxification and utilization as a sole carbon source. Such ecological establishment of *Sphingobium* subsequently influences the physiology and responses of the host plant.

Metabolic associations between PSMs and root-associated bacteria have been consistently observed across various plant species; however, their ecological significance remains unresolved. In various plants, such as sesame, *Arabidopsis*, maize, and soybean, certain bacterial taxa possess gene clusters that enable them to utilize specialized metabolites derived from their hosts (Aoki et al., 2024; Huang et al., 2019; Kumano et al., 2016; Thoenen et al., 2024). While plant roots release abundant primary metabolites that can serve as general carbon sources for rhizosphere microorganisms (Hemelda & Noutoshi, 2025; Tsai et al., 2025), the ecological significance of PSMs utilization remains unclear. One possibility is that the ability to metabolize PSMs contributes to niche differentiation among root-associated microbes, in addition to serving as a nutritional strategy (Bulgarelli et al., 2013). Consistent with this idea, our results demonstrate that the ability to catabolize tomato PSM, α-tomatine, contributes to the successful enrichment of *Sphingobium* sp. RC1 in α-tomatine-rich environments.

Recent research has identified genes involved in primary metabolism and transport that are implicated in successful root colonization. For example, inositol metabolism and transport have been linked to the process of root colonization during *Arabidopsis*–*Pseudomonas* interactions (O’Banion et al., 2023; Sánchez-Gil et al., 2023), whereas hemicellulose metabolism and transport are suggested to provide a competitive advantage for the colonization of plant roots by *Flavobacterium* sp. (Martin et al., 2025). In addition to the metabolic capacity towards plant-derived primary metabolites, our data indicate that metabolism of tomato PSM enables *Sphingobium* sp. to resist toxicity and occupy a host-specific niche shaped by tomato root exudates. The delayed degradation of α-tomatine observed in RC1 Δ*gh* compared to RC1 wild-type suggests that additional glycoside hydrolases may contribute to α-tomatine catabolism in the absence of GH3-4 and GH39-1. These alternative enzymes may exhibit lower activity toward α-tomatine or may be induced following exposure to the compound, potentially accounting for the delayed but nearly complete degradation observed after 36 hours. Although tomatidine concentrations decreased in both RC1 wild-type and RC1 Δ*gh*, neither strain was able to grow using tomatidine as the sole carbon source. While the early steps of sapogenin degradation in RC1 have been characterized (Nakayasu et al., 2023), the subsequent metabolic fate of tomatidine remains unclear. Further investigation of the downstream metabolic pathway is needed to clarify how tomatidine is metabolized and whether its degradation products can be utilized for bacterial growth.

These findings align with a currently accepted scenario for plant-mediated microbiome assembly, in which primary metabolites in root exudates initially trigger a substrate-dependent shift in the rhizosphere microbial community, whereas plant specialized metabolites further refine the community composition in a manner dependent on the host genotype (Bulgarelli et al., 2013). In this scenario, α-tomatine serves not only as a nutrient but also as a niche-defining compound that promotes metabolically adapted commensals in the tomato rhizosphere. The presence of PSM-catabolizing genes in rhizosphere bacteria is considered advantageous for their adaptation to roots and the rhizosphere. In fact, α-tomatine catabolic genes are not ubiquitous among *Sphingobium* strains but are enriched in those from tomato roots (Nakayasu et al., 2023), and the horizontal gene transfer of nicotine catabolism genes has recently been identified as a mechanism for root colonization in tobacco (Shimasaki et al., 2026).

In addition to bacterial persistence, our data indicate a reciprocal response from the host plant. RC1 treatment induced the expression of genes related to α-tomatine biosynthesis in tomato roots. Given that α-tomatine is a major plant specialized metabolite in tomato roots and can be catabolized by *Sphingobium* spp., these observations suggest a potential link between α-tomatine metabolism and RC1–tomato interactions. Similar associations, in which root-associated bacteria induce the synthesis of metabolites, have been reported in *Arabidopsis – Pseudomonas* interactions and rhizobacterial inoculation (Jeon et al., 2022; Stringlis et al., 2018). The induction of PSM biosynthesis may enhance the interaction between PSM-catabolizing bacteria and host plants. However, it remains unclear whether the induction of α-tomatine biosynthetic genes directly contributes to bacterial nutrition or instead reflects an indirect host response to bacterial colonization. In addition, the newly synthesized α-tomatine might be actively secreted into the rhizosphere and/or concurrently degraded by the colonized RC1 strains within root tissues or after secretion into the rhizosphere, potentially limiting its accumulation in roots.

It is tempting to hypothesize that bacteria capable of degrading PSMs confer beneficial effects on plants. Plant growth-promoting rhizobacteria affect post-embryonic root development through multiple mechanisms, including modulation of cell division, differentiation, and phytohormone-related pathways (Verbon & Liberman, 2016). RC1 contains genes in the IAA biosynthesis pathway, and the expression of these genes is increased by α-tomatine treatment (Nakayasu et al., 2023). Indeed, RC1 synthesizes indole-related compounds in vitro, aligning with a previous study that demonstrated that *Sphingobium* sp. produces auxin and promotes root elongation (Verbon & Liberman, 2016). Upon colonization of *Sphingobium* RC1 on tomato roots, this bacterium promotes root growth, accompanied by changes in the expression of host genes associated with cell wall modification, including expansins, xyloglucan endotransglucosylase/hydrolases (XTHs), and endo-1,4-β-glucanases. Root elongation requires coordinated cell expansion and cell wall remodeling mediated by expansins (Cosgrove, 2024), as demonstrated by *GmEXP1* soybean (Lee et al., 2003) and *EXPA5* upregulation in *Arabidopsis* (Xu et al. 2014). Moreover, XTH and endo-1,4-β-glucanase genes are auxin-responsive during tomato cell expansion (Catalá et al., 1997). Corroborating this interpretation, inoculation of *Arabidopsis* with auxin-producing *Azospirillum brasilense* enriches GO terms related to the cell wall and results in significant alterations in root morphology (Spaepen et al., 2014). RC1 may promote root elongation by triggering auxin-mediated cell wall remodeling. However, whether RC1-derived IAA directly mediates these transcriptional changes and contributes to root growth remains to be determined. Furthermore, genomic analysis of RC1 revealed genes associated with phosphate solubilization and siderophore production, with certain genes being activated by α-tomatine (Supplementary Figure S7, Yamazaki et al. 2026). Future studies employing IAA biosynthesis-deficient mutants in both wild-type RC1 and RC1 Δ*gh* backgrounds, along with a systematic evaluation of these additional PGP (Plant growth promotion) traits, will be essential to pinpoint the exact bacterial factors driving root growth promotion. The root growth-promoting effect was not observed for the RC1 *Δgh* mutant, despite its ability to synthesize auxin in vitro. The RC1 *Δgh* exhibited reduced α-tomatine catabolic capacity and impaired root colonization. The diminished growth promotion can be attributed to the reduced ability of the mutant to establish and maintain an association with tomato roots. Although genetic complementation was not performed in this study, future complementation analyses will confirm the roles of *gh3-4* and *gh39-1* in α-tomatine catabolism, rhizosphere persistence, and subsequent plant growth promotion.

Overall, our study provides evidence supporting a mutually beneficial interaction in which α-tomatine released by tomato roots can be metabolized by *Sphingobium* spp., while the presence of *Sphingobium* sp. RC1 is associated with enhanced tomato root growth. These results may explain why the enrichment of *Sphingobium* spp. in the tomato rhizosphere has been repeatedly observed under diverse growth conditions (Nakayasu, et al., 2023; Takamatsu et al., 2023), indicating a stable association between tomatoes and *Sphingobium* spp. Although our findings are based on a simplified one-to-one interaction, they are consistent with a community-level study, in which synthetic communities containing *Sphingobium* sp. have been shown to enhance tomato growth (Yamazaki et al., 2026). These findings suggest that stress-mitigating microbiota, structured by PSMs (Harbort et al., 2020; Stringlis et al., 2018; Thoenen et al., 2023; Yu et al., 2021), include a keystone species capable of catabolizing PSMs. In fact, *Enterobacter* strains capable of degrading cucurbitacins are pivotal in facilitating this function (Zhong et al., 2022). Given that bacterial metabolic activities can differ substantially in community contexts compared to monocultures (Thoenen et al., 2025), future studies integrating α-tomatine metabolism into community-level frameworks will be important for elucidating how plant specialized metabolites shape rhizosphere microbiota. From an applied perspective, beneficial microbial inoculants often face challenges with unstable colonization when introduced as single strains (Copeland et al., 2025). Our findings indicate that incorporating bacteria capable of catabolizing PSMs into microbial consortia can enhance persistence and functional outcomes by aligning microbial metabolic traits with the host chemical environment. Together, our results highlight α-tomatine catabolism as a mechanistic link between tomato specialized metabolism and potentially beneficial plant–microbe interactions in the rhizosphere.

## Acknowledgments

We thank Dr. Yoshikazu Shimoda, Dr. Kojiro Takanashi, and Dr. Hisayuki Mitsui for providing plasmid vector pK18mobsacB. We would like to thank Ms. Keiko Kanai, Ms. Rie Mizuno, and Ms. Kyoko Mogami for technical assistance; Dr. Tomohisa Shimasaki for helpful discussion. We also thank DASH/FBAS, the Research Institute for Sustainable Humanosphere, Kyoto University.

## Competing interests

Conflicts of interest: The authors declare no conflicts of interest.

## Author contributions

K.T. and A.S. conceived and designed the research. K.Y. and A. S. supervised the experiments. K.T., K.N., T.S., H.Y., and M.N. generated and characterized gene disruption mutants. K.T., A. J. N., S. Y., and Y.A. performed RNA-seq experiments and transcriptome analysis. K.T. and K.N. analyzed root colonization, tomato growth, and auxin synthesis. K.T. and A.S. wrote the article with contributions of all the authors. A.S. agreed to serve as the authors responsible for contact and to ensure communication.

## Data availability

The tomato transcriptome sequencing datasets supporting the results of this study are publicly available at the DNA Data Bank of Japan (DDBJ) (https://www.ddbj.nig.ac.jp) (DRA026121). Other data underlying this article will be shared upon reasonable request to the corresponding author.

## Funding

This work was supported by GteX Program (JPMJGX23B2 to A.S.) and JST-CREST grant (JPMJCR17O2 to A.S.); JSPS KAKENHI (21H02329 and 24K01894 to A.S.); and a grant from the Research Institute for Sustainable Humanosphere (Mission 1), Kyoto University), JST SPRING (JPMJSP2110 to K.T.), and JSPS KAKENHI (JP26KJ0100 to K.T.).

---

**Figure S1.**
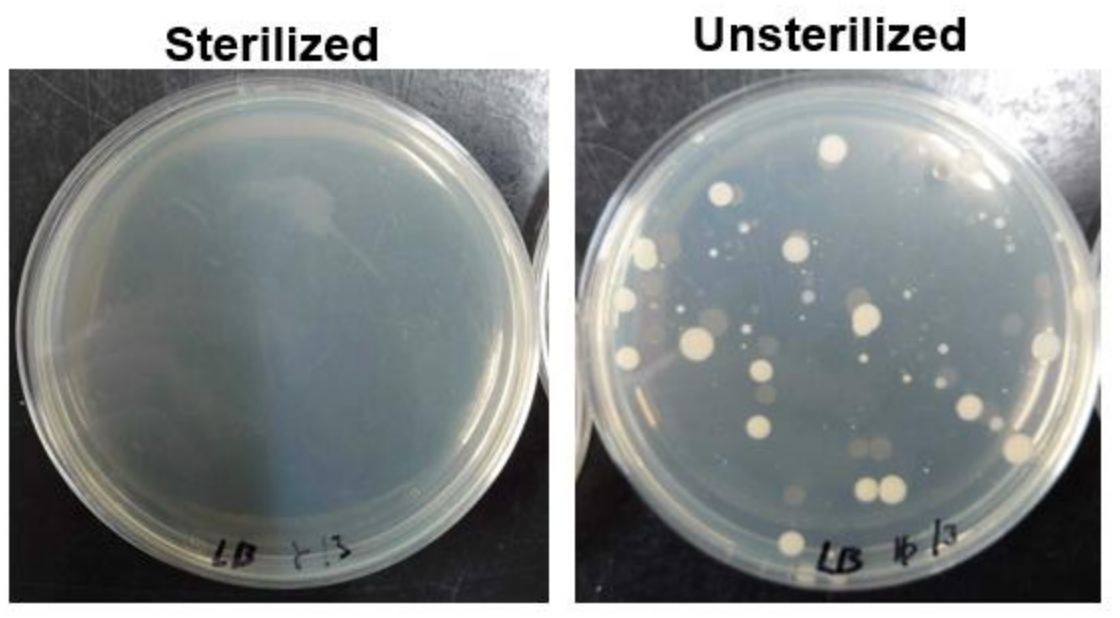
Verification of the maintenance of sterile conditions in γ-irradiated field soil during tomato cultivation. Tomato plants were grown for three weeks in γ-irradiated field soil using plant cultivation pots. After cultivation, soil suspensions were plated onto agar medium to assess microbial contamination.

**Figure S2.**
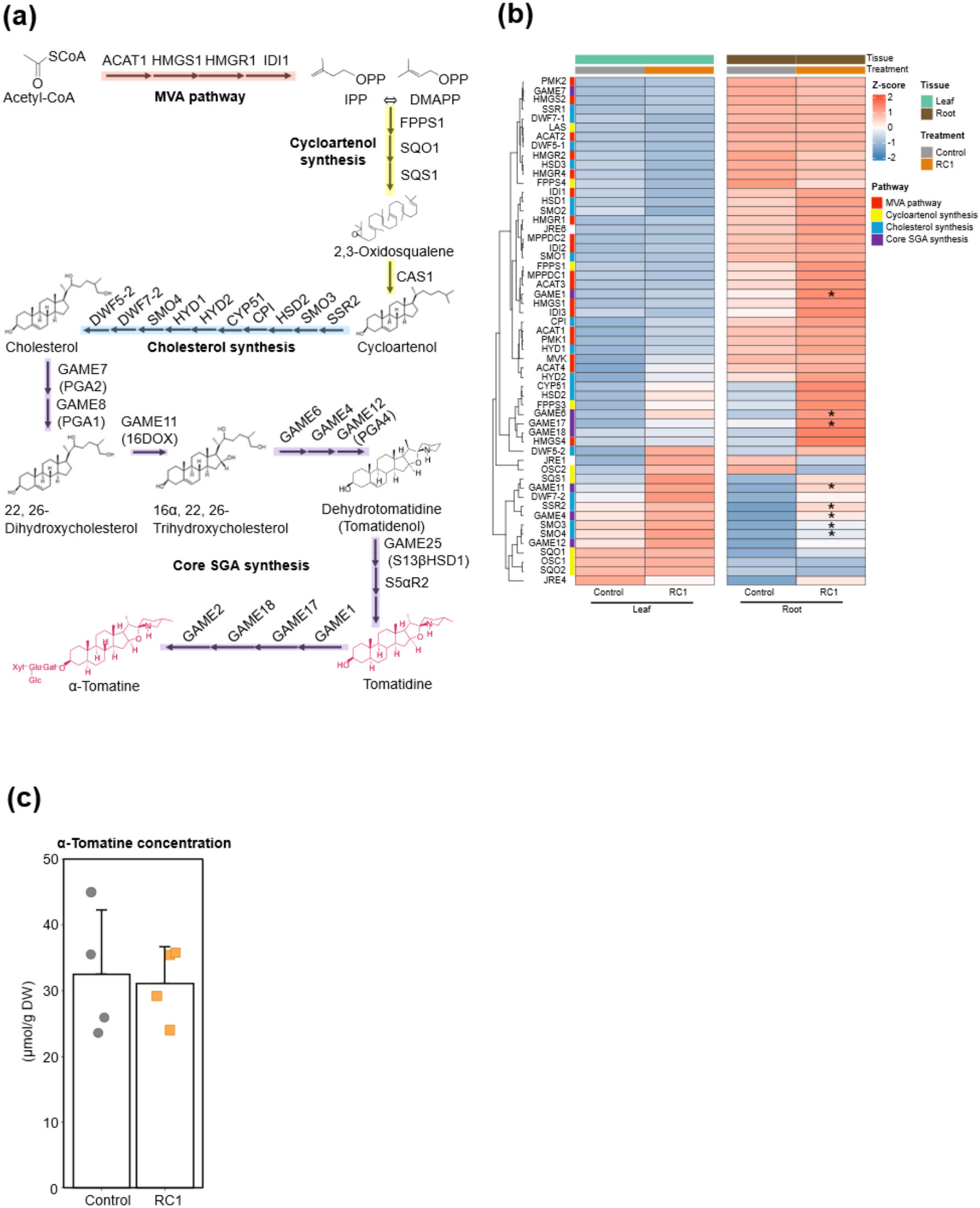
RC1 inoculation-induced α-tomatine biosynthesis-related gene expression responses. (a) α-Tomatine biosynthesis pathway. (b) Heatmap of α-tomatine biosynthesis-related genes. Genes (columns) and samples (rows) were clustered. Colors indicate the z-score (full data in Dataset S6). Each condition *n* = 4. Asterisks denote significance of gene expression FDR < 0.05* (c) Quantification of α-tomatine in tomato roots with or without RC1 inoculation. No statistically significant difference was observed between the treatments.

**Figure S3.**
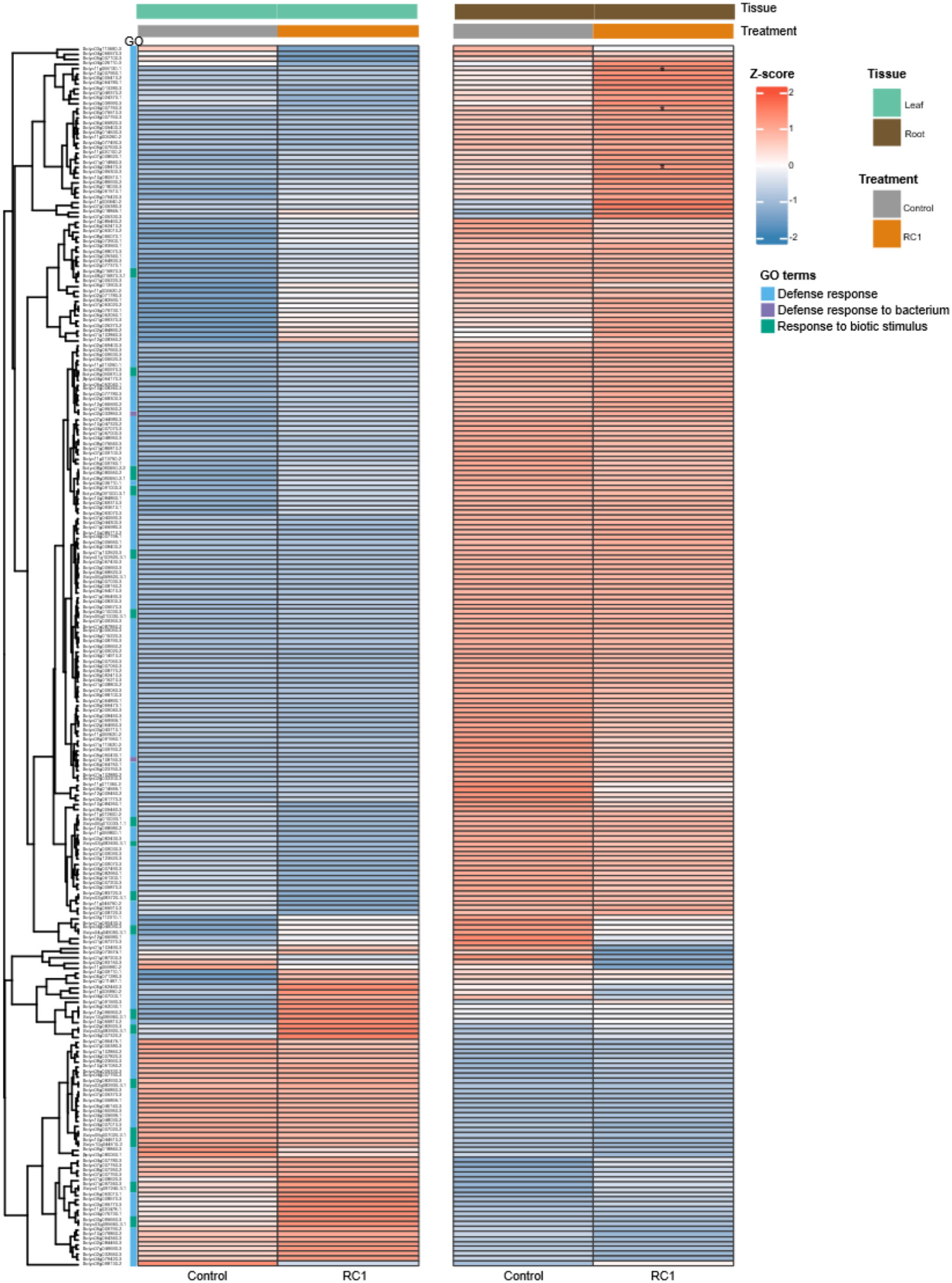
Heatmap of RC1 inoculation-induced plant defense-related gene expression responses. Two GO terms (GO:0006952_ defense response, GO:0009816_ defense response to bacterium). Colors indicate the z-score. (Full data in Dataset S7). Each condition *n* = 4. Asterisks denote significance of FDR < 0.05*)

**Figure S4.**
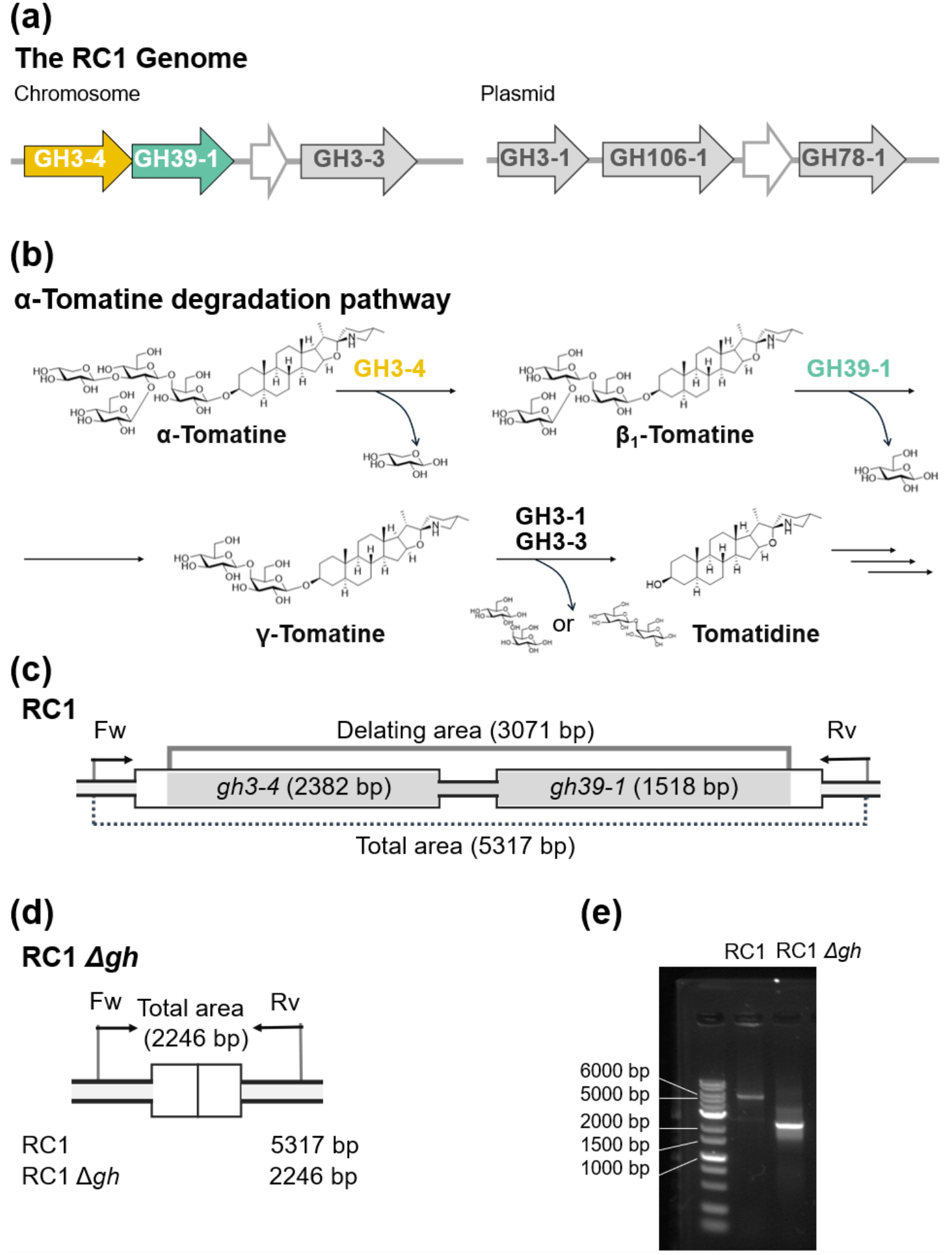
α-Tomatine degradation pathway of *Sphingobium* sp. RC1 and the position of glycoside hydrolase (GH) genes on the genome and the generation of gene deletion strain. (a) Positions of *gh3-4* and *gh39-1* on the RC1 genome sequence. (b) α-Tomatine degradation pathway. (c) Original total genome area of *gh3-4* and *gh39-1* in RC1 wild-type. (d) Deleted genome area of *gh3-4* and *gh39-1* in RC1. (e) Verification of *gh3-4* and *gh39-1 gene* deletion by PCR.

**Figure S5.**
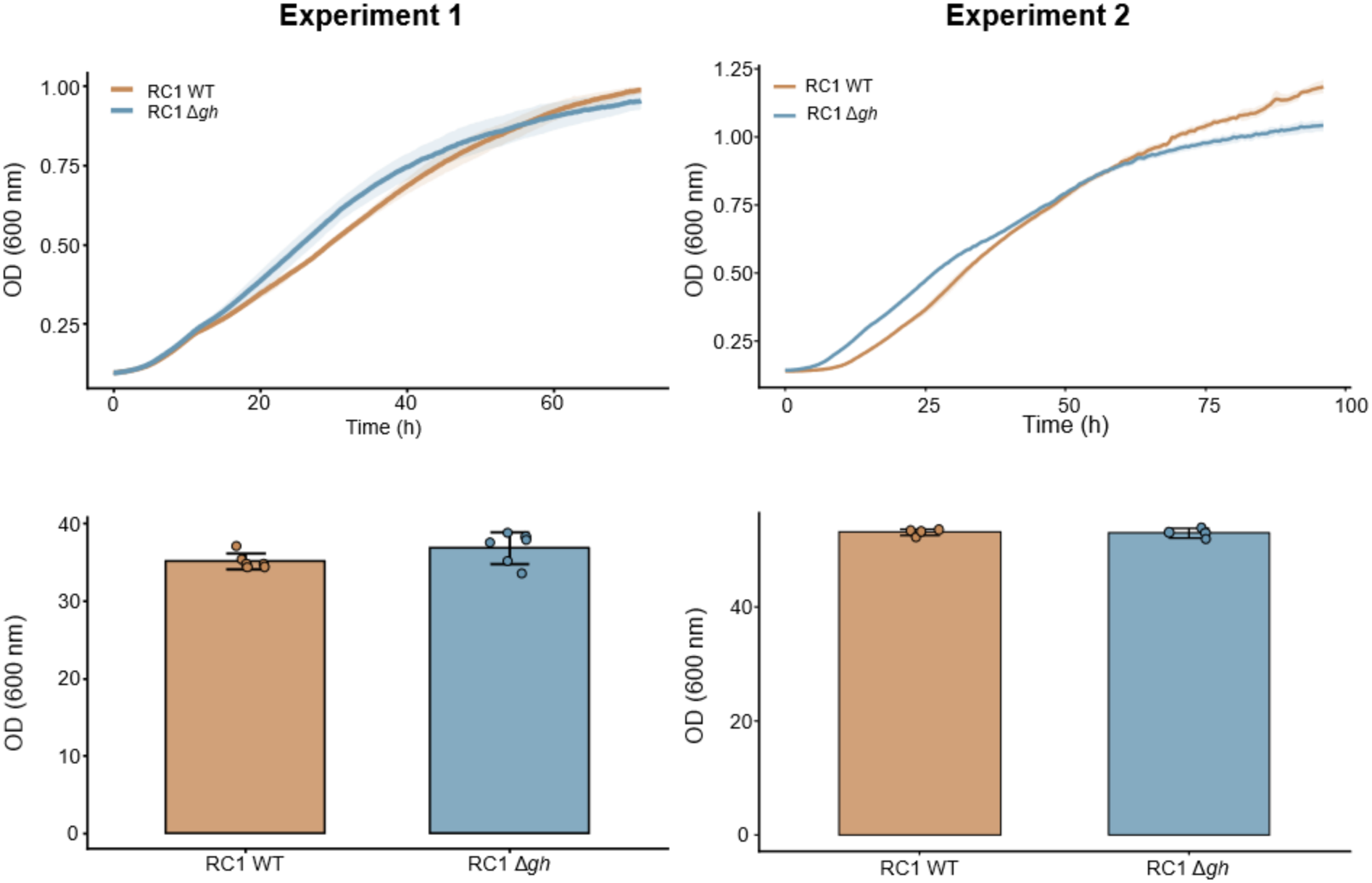
Comparison of growth between RC1 wild-type and RC1 Δ*gh* under control conditions. Growth curves (upper panels) and corresponding AUC (lower panels) of RC1 wild-type and RC1 Δ*gh* in two independent experiments (Experiment 1, left; Experiment 2, right). Lines and shaded areas represent the mean ± SD of OD_600_ measurements. Bars represent the mean ± SD of AUC values, with individual data points shown as dots. Each experiment included six (Experiment 1) or four (Experiment 2) replicates per strain. Statistical comparisons of AUC values between strains were performed using two-sided Welch’s t-tests. No statistically significant differences were detected between RC1 wild-type and the RC1 Δ*gh* in either experiment (*P* > 0.05).

**Figure S6.**
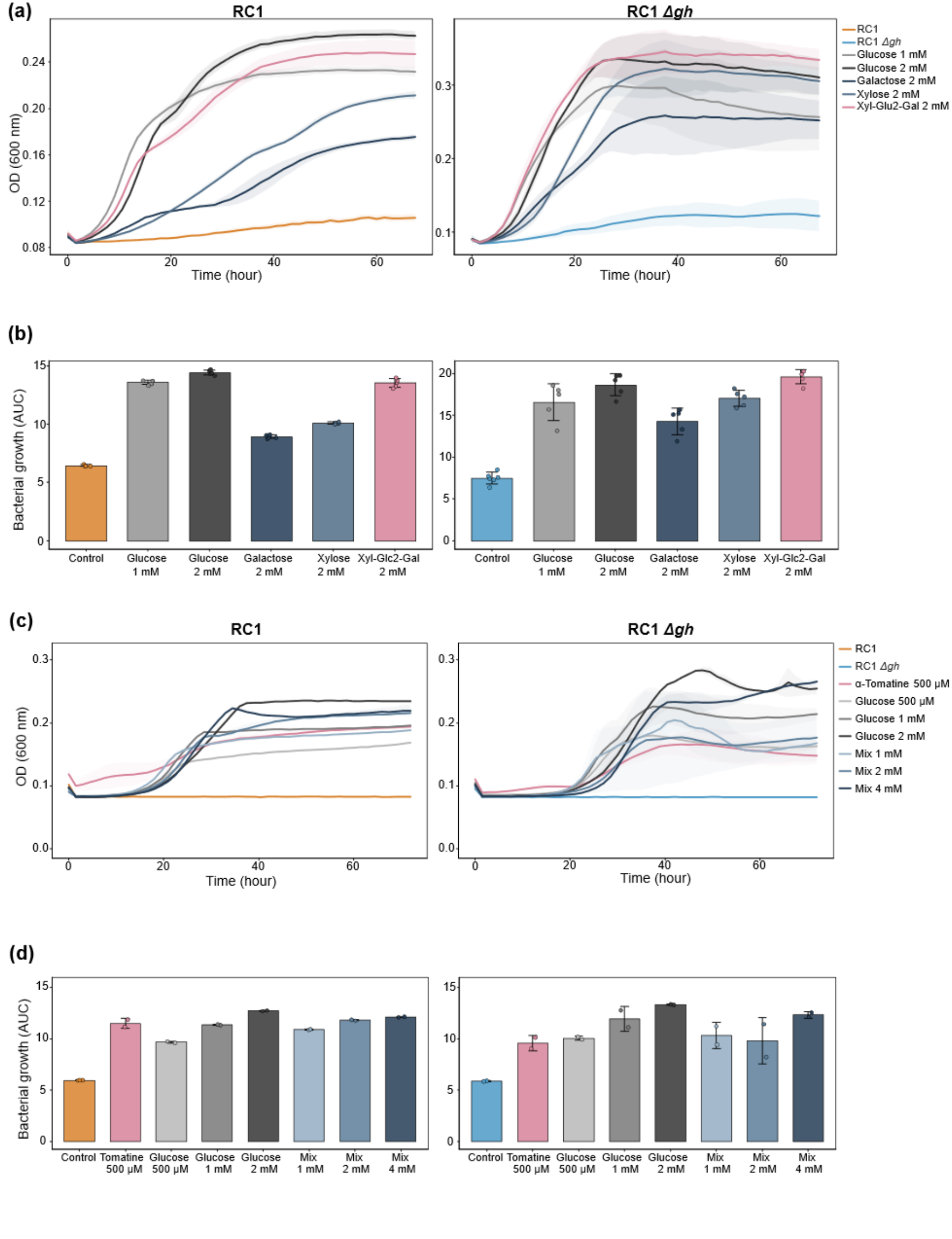
Growth of RC1 wild-type and the RC1 Δ*gh* under different substrate-supplemented conditions. (a, c) Growth curves of RC1 wild-type and the RC1 Δ*gh* measured as optical density at 600 nm. (a) Bacterial growth under control conditions or in the presence of glucose (1 or 2 mM), galactose (2 mM), xylose (2 mM), or a mixture of sugars (Xyl–Glu2–Gal). (c) Bacterial growth under control conditions or in the presence of α-tomatine (500 µM), glucose (500 µM, 1 mM, or 2 mM), or sugar mixtures (Mix; 1, 2, or 4 mM). (b, d) AUC values calculated from the growth curves shown in (a) and (c), respectively. Lines and shaded areas represent the mean ± SD of OD_600_ measurements. Bars represent the mean ± SD of AUC values, with individual data points shown as dots.

**Figure S7.**
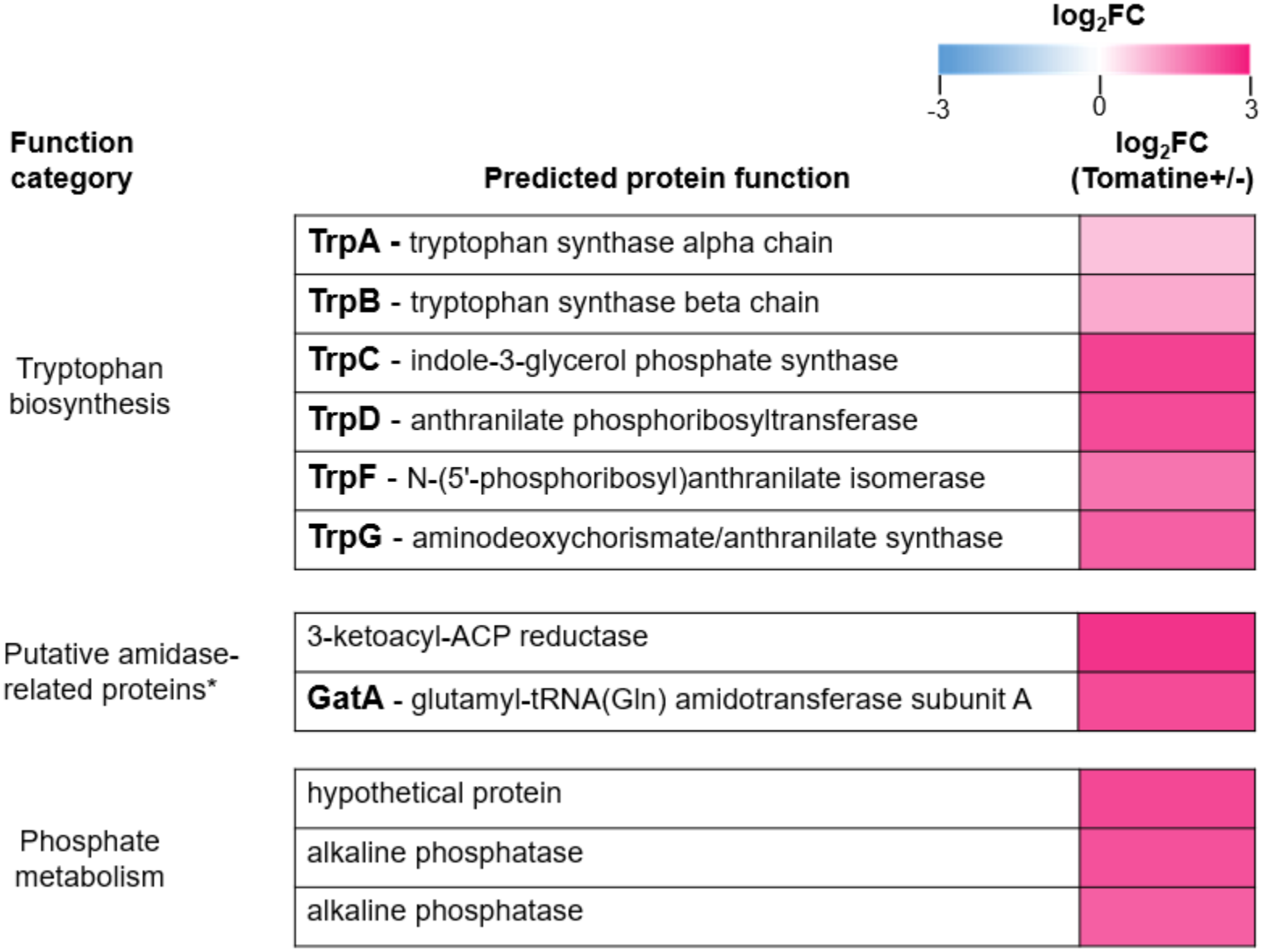
Putative plant growth promotion-related genes in RC1 and their transcriptional responses to α-tomatine. Genes potentially involved in plant growth promotion were identified based on genome annotation of RC1. The selected genes include those associated with tryptophan biosynthesis, putative amidase activity, and phosphate metabolism. Colors indicate the log₂ fold changes (log₂FC) in gene expression in the presence of α-tomatine relative to the untreated control, as determined by RNA-seq analysis. Positive and negative log₂FC values indicate increased and decreased transcript abundance, respectively, upon α-tomatine treatment. *Putative amidase-related proteins were identified based on sequence motif analysis and genome annotations. Their involvement in IAA biosynthesis remains unverified.

## Notes

### Competing Interest Statement

The authors have declared no competing interest.

